# Egg-accessory cells show evolutionary parallels in sperm and pollen tube guidance

**DOI:** 10.64898/2026.12.15.774094

**Authors:** Yukiho Toyama, Satohiro Okuda, Keiko Kano, Emi Mishiro-Sato, Shinya Sato, Takamasa Suzuki, Yasuko Ito-Inaba, Shinichi Miyamura, Tetsuya Higashiyama

## Abstract

Successful fertilization requires precise encounters between male and female gametes. Across land plant evolution, guidance shifted from motile sperm to pollen tubes, but how female cells contribute to these contrasting guidance systems remains unclear. Here, we investigated sperm guidance in *Cycas revoluta*, a seed plant retaining motile sperm. Selective disruption of archegonial cells revealed that egg-adjacent neck cells are major contributors to sperm retention near archegonia. Proteomic and transcriptomic analyses indicated prominent neck-cell secretory activity. Comparative transcriptomics identified shared orthogroups containing genes upregulated in neck cells and angiosperm synergids, associated with secretory and cell-surface functions potentially involved in interactions with male targets, including physical contact. Despite guiding fundamentally different male targets, egg-accessory cells exhibit unexpected functional and molecular parallels.

## Main Text

The evolutionary transitions from fertilization mediated by motile sperm (zooidogamy) to delivery of nonmotile male gametes by pollen tubes (siphonogamy) transformed male–female interactions in land plants (*1*, *2*). Siphonogamy is thought to have arisen independently in angiosperms and siphonogamous gymnosperms (*3–6*). Among extant seed plants, cycads and *Ginkgo biloba* retain motile sperm despite possessing pollen tubes (*7*, *8*). Unlike sperm of bryophytes and ferns, which swim through external water, cycad and *G. biloba* sperm develop within pollen tubes and are released near the female gametophyte (*1*). Thus, pollen tube growth is followed by an essential phase in which motile sperm swim directly toward the egg cell. How female cells contribute to sperm guidance in this system, and how their roles compare with those in pollen tube guidance, remains unclear.

In angiosperms, pollen tubes are guided toward the female gametophyte by successive signals from maternal tissues (*9*). Synergid cells, located adjacent to the egg, play central roles in pollen tube guidance and reception (*10–15*). For example, in *Torenia fournieri* and *Arabidopsis thaliana*, synergid cells secrete LURE peptides as pollen tube attractants (*16–18*). In *A. thaliana*, pollen tube reception involves synergid-expressed factors, including the receptor-like kinase FERONIA (FER) and glycosylphosphatidylinositol (GPI)-anchored early nodulin-like (ENODL) proteins (*12*, *19–21*). These and numerous other molecular factors contribute to synergid-mediated pollen tube guidance and reception, enabling pollen tube arrival at the egg apparatus and subsequent sperm cell discharge for fertilization.

In contrast to the characterized roles of synergid cells in angiosperms, the contributions of female gametophytic cells to motile sperm guidance in cycads and *G. biloba* remain poorly understood. In these gymnosperms, archegonia comprise a large egg cell embedded within the female gametophyte and neck cells protruding from its surface (*22*, *23*). Motile sperm pass through the narrow opening between neck cells to reach the egg, placing neck cells in a position to interact directly with approaching sperm (*24–27*). In *G. biloba*, ultrastructural observations revealed numerous vesicles and pronounced plasma membrane folding in neck cells around fertilization, suggesting secretory activity (*28*). Similarly, globose particles observed in *Cycas revoluta* neck cells shortly before fertilization have been proposed to be associated with secretion (*26*). Yet the contributions of individual archegonial cell types to sperm behavior remain unresolved. The egg-adjacent position of neck cells has prompted comparisons with angiosperm synergid cells, but whether these cells share functional roles or molecular characteristics in male guidance remains unknown.

Here, using field-collected *C. revoluta* samples obtained during the short fertilization period, we investigated whether archegonial neck cells contribute to motile sperm guidance through semi-*in vivo* assays and selective cell disruption. The suggested role of neck cells in sperm–archegonium interactions was further supported by evidence of their active secretory function, revealed by integrating fertilization-fluid proteomics and cell-type-specific transcriptomics. Genes specifically expressed in both neck cells and angiosperm synergid cells suggested shared functional roles of these egg-adjacent cells in interactions with different types of male targets.

## Results

### Archegonial tissues influence sperm behavior

Because cycad sperm are released from pollen tubes near the archegonia, we hypothesized that archegonial tissues influence their swimming behavior. We therefore repeatedly observed seasonally restricted fertilization events at multiple field sites spanning a broad latitudinal range in Japan and compared sperm movement with and without exposed archegonial tissues. In *C. revoluta*, fertilization is broadly synchronized within a female cone but occurs sequentially among ovules. At the optimal stage for sperm isolation, fertilization fluid begins to accumulate in the archegonial chamber before sperm release (Fig. 1A). Approximately 20% of dissected ovules were at this stage, yielding several intact sperm per ovule using a previously developed isolation medium (*3*). The archegonium comprises a large egg cell embedded in the female gametophyte and four neck cells forming a narrow opening for sperm entry (Fig. 1A). Before fertilization, degeneration of the ventral canal nucleus leaves a medium-filled space between the neck cells and the egg cell (*22*, *23*). Hereafter, the egg cell and this space are collectively termed the “egg-containing region.”

**Fig. 1.**
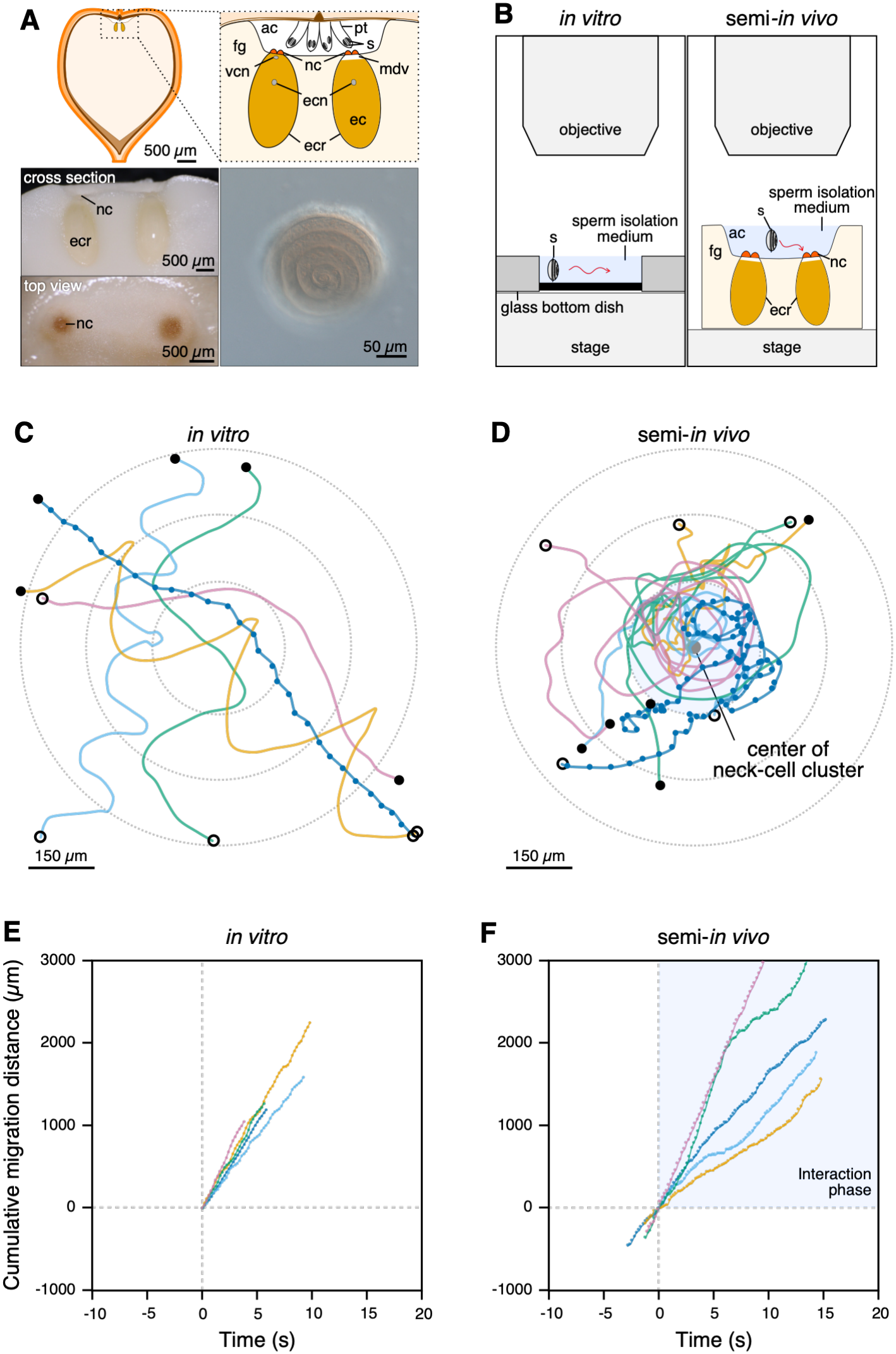
Semi-*in vivo* observation system for examining sperm-archegonium interactions. (**A**) Schematics and images of female gametophyte (fg) within the ovule. Schematics show an ovule longitudinal section (upper left) and enlarged archegonia (upper right). Archegonia comprise neck cells (nc) and egg-containing regions (ecr), each containing an egg cell (ec), its nucleus (ecn), and a ventral canal cell nucleus (vcn). Before fertilization, medium derived from vcn degeneration (mdv) forms between the nc and ec. Pollen tubes (pt) containing sperm (s) extend into the archegonial chamber (ac). Photographs show longitudinal and top views of fg (bottom left) and isolated sperm (bottom right). (**B**) Experimental system for observing sperm swimming. The glass bottom dish (*in vitro*) and ac (semi-*in vivo*) were filled with sperm isolation medium. (**C** and **D**) Representative trajectories of five sperm observed in each system. Open and filled circles indicate starting and end points, respectively. Dots indicate sperm positions at 0.2-s intervals. Center points correspond to the center of the neck-cell cluster. (**E** and **F**) Cumulative migration distances of the five sperm at 0.2-s intervals. Under semi-*in vivo* condition, *t* = 0 marks the first approach within 150 µm of the neck-cell cluster center, initiating the interaction phase (blue background).

We compared sperm swimming in a glass-bottom dish (*in vitro*; Movie S1) with swimming in the exposed archegonial chamber (semi-*in vivo*; Fig. 1B and Movie S2). Sperm positions were tracked at 0.2-s intervals (Data S1 to S3). *In vitro*, sperm followed regular meandering trajectories, whereas semi-*in vivo* they frequently approached and remained near the neck-cell cluster (Fig. 1, C and D). This behavior was particularly apparent within 150 µm of the cluster center, a range compatible with contact given the approximate diameters of sperm (~200 µm) and neck cells (~50 µm; fig. S1). Despite these differences in swimming patterns, sperm continued to swim under both conditions (Fig. 1, E and F). These observations indicate that the archegonial environment promotes sperm retention near the neck-cell cluster, raising the question of which archegonial cells contribute to this behavior.

### Neck cells play a principal role in sperm guidance

To determine the respective contributions of neck cells and the egg-containing region to sperm retention, we established five experimental conditions (Fig. 2A): [1] intact archegonia, [2] disrupted neck cells with the egg-containing region retained, [3] removal of the egg-containing region with neck cells retained, [4] disrupted neck cells and removal of the egg-containing region, and [5] removal of both regions together with the surrounding female gametophytic tissue. All four neck cells were ruptured using a fine glass capillary, whereas the egg-containing region was removed using a scalpel. The selectivity of neck-cell disruption was confirmed by the absence of material released from the egg-containing region (fig. S2). Under each condition, sperm were introduced into the exposed archegonial chamber in sperm isolation medium.

**Fig. 2.**
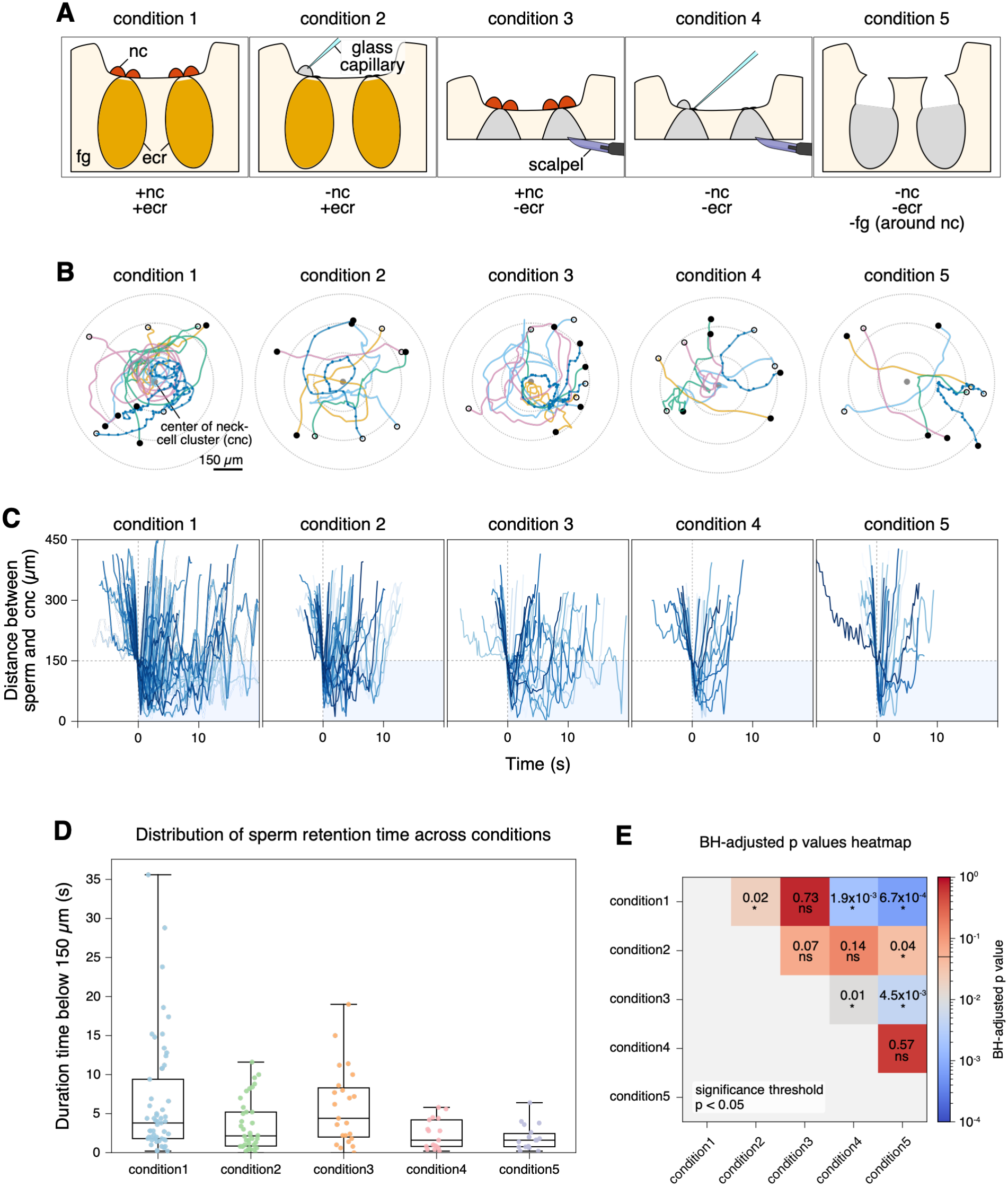
Sperm swimming behavior following selective disruption of archegonial cells. (**A**) Five experimental conditions in the semi-*in vivo* system. For condition 2 to 4, neck cells (nc) were disrupted using a fine glass capillary, and egg-containing regions (ecr) and surrounding female gametophyte (fg) were cut with a scalpel. For condition 5, nc and ecr were disrupted together with surrounding fg using needles. (**B**) Representative trajectories of five sperm per condition. Open and filled circles indicate starting and end points, respectively. Dots along one trajectory indicate sperm positions at 0.2-s intervals. Center points correspond to the center of neck-cell cluster (cnc). (**C**) Overlaid trajectories of sperm distance from cnc over time for conditions 1–5 (*n* = 79, 53, 28, 24, and 25, each of cropped movies). The first approach within 150 µm of cnc was defined as *t* = 0. (**D**) Sperm retention times for conditions 1–5 (*n* = 57, 38, 23, 17, and 18, the same sperm were averaged). Boxes indicate interquartile ranges; center lines, medians; whiskers, minimum and maximum values; and dots, individual measurements. (**E**) Pairwise comparisons using Welch’s *t*-test. Benjamini–Hochberg-adjusted *P* values are shown in each box. *p < 0.05; ns, not significant.

We recorded 79, 53, 28, 24, and 25 sperm under conditions 1 to 5, respectively, and analyzed their trajectories (Fig. 2B and Movies S2 to S6 and Data S3 to S7). Representative trajectories showed that sperm remained near the neck-cell cluster for prolonged periods with intact archegonia (condition 1), often appearing to cling to the neck cells. Disruption of neck cells alone (condition 2) reduced this retention, whereas removal of the egg-containing region with neck cells intact (condition 3) largely preserved it. When both regions were disrupted or removed (conditions 4 and 5), sperm generally passed through without prolonged retention. Distance–time profiles further illustrated these differences (Fig. 2C). Sperm remained near the neck-cell cluster for extended periods under conditions 1 and 3, whereas those under conditions 4 and 5 showed little retention. Under condition 2, both prolonged and brief retention periods were observed, with overall weaker sperm retention than under conditions 1 and 3. Sperm continued swimming under all conditions (fig. S3), indicating altered swimming behavior rather than immobilization. To quantify sperm retention, we defined retention time as the interval from the first entry into the region within 150 µm of the neck-cell-cluster center to the last recorded presence within that region (Fig. 2D and fig. S1 and Data S8). The retention times were significantly shorter under conditions 2, 4, and 5 than under condition 1 (pairwise Welch’s t-tests with Benjamini–Hochberg correction; Fig. 2E and Data S9). No significant difference was detected between conditions 1 and 3, supporting a major contribution of neck cells to sperm retention near the archegonium. The difference between conditions 2 and 3 was also not significant, so a contribution from the egg-containing region cannot be excluded.

Nevertheless, we observed a sperm entering the egg-containing region after neck-cell disruption (condition 2; fig. S4 and Movie S7). Because direct entry events were rare, this observation does not establish the contribution of the egg-containing region to sperm entry or whether additional signals are required. Together, these results indicate that neck cells play a major role in retaining motile sperm near the archegonium. This retention may involve diffusible factors released by neck cells, contact-associated interactions between neck cells and sperm, or both.

### Neck cells exhibit molecular signatures of secretory activity

The contribution of neck cells to sperm retention raised the possibility that extracellular molecules influence interactions between neck cells and motile sperm. We therefore integrated fertilization-fluid proteomics with cell-type-specific transcriptomics to identify proteins detected in the fluid whose expression patterns suggest a neck-cell origin.

We collected fertilization fluid directly from the archegonial chambers and performed LC–MS-based proteomic analysis using three biological replicates. Using our previous coding-sequence reference (*3*), expanded with short sequences from the present RNA-seq data, we identified 2,788 protein-coding genes corresponding to proteins detected in the fertilization fluid (Data S10 to S13). Because the collected fluid contained components derived from the female gametophyte, pollen tubes, and sperm, proteomic detection alone could not establish the cellular origins of these proteins. We then examined the expression patterns of the corresponding genes using transcriptomes from neck cells, egg cells, other female gametophytic tissues, and male cells. Principal component analysis (PCA) revealed distinct expression profiles among these five cell types (PC1, 42.7%; PC2, 20.7%; Fig. 3A). Neck and egg cells were sampled at three developmental stages, approximately one week before fertilization, three days before fertilization, and the day of fertilization. Although developmental-stage differences were detected, these were small relative to the difference between egg and neck cells (cell type, R² = 0.79; stage within cell type, R² = 0.14; Data S13). We therefore analyzed the nine samples from each cell type together. Among genes corresponding to proteins detected in the fertilization fluid, 54 were classified as neck-cell-specific and 145 as egg-cell-specific differentially expressed genes (DEGs) (Fig. 3B and fig. S5 and Data S13). These genes were considered candidates encoding neck- or egg-cell-derived proteins in the fertilization fluid.

**Fig. 3.**
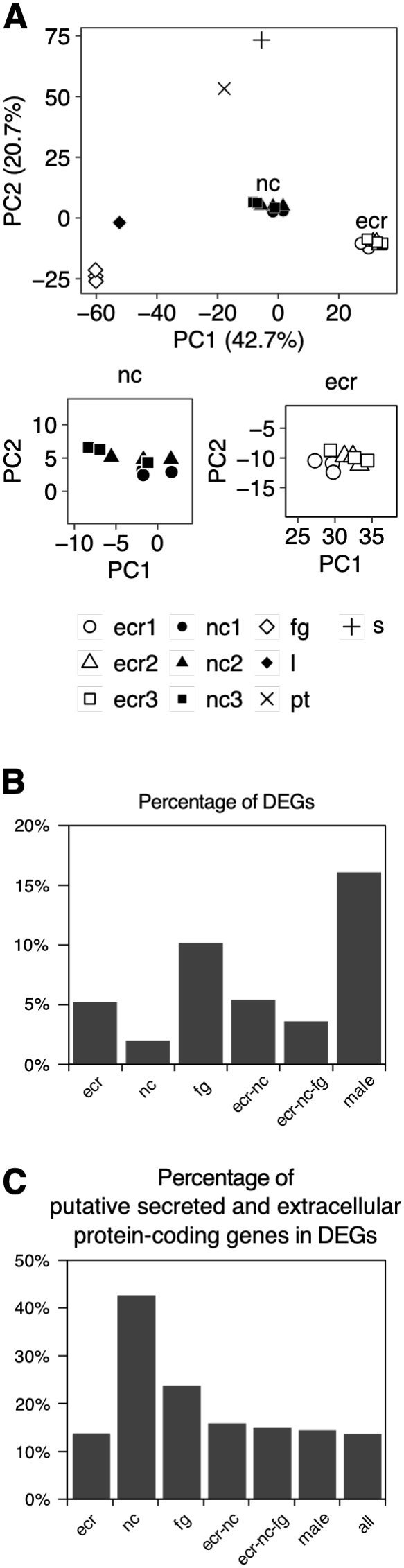
Cell-type-associated expression dynamics of 2,788 genes encoding components of fertilization fluid. (**A**) Principal component analysis (PCA) of the expression patterns of 2,788 genes. PC1 and PC2 explained 42.73% and 20.74% of the variance. (**B**) Bar graph showing the percentages of DEGs in each cell type among the 2,788 genes. (**C**) Bar graph showing the percentages of putative secreted and extracellular protein-coding genes within the DEGs of each cell type. ecr, egg-contaning region; nc, neck cell; fg, female gametophyte; pt, pollen tube; s, sperm; l, leaf; ecr-nc, egg-containing region and neck cell; ecr-nc-fg, egg-containing region, neck cell, and female gametophyte; male, pollen tube and sperm.

Predicted secreted proteins, defined by the presence of signal peptides and absence of transmembrane domains, accounted for 23 of 54 neck-cell-associated candidates (42.6%), the highest proportion among the cell types examined, compared with 13.8% of egg-cell-associated candidates (Fig. 3C; Tables S1 and S2; Data S13). Neck-cell candidates included extracellular enzymes, such as glucosidases, lipases, and proteases, potentially involved in modifying the extracellular environment. Arabinogalactan proteins (AGPs) and an early nodulin-like (ENODL) protein were also identified, suggesting possible roles for cell-surface-associated components in physical interactions between neck cells and sperm (Table S1). Cysteine-rich proteins (CRPs), including a lipid transfer protein in neck-cell candidates and STIG1-like proteins in egg-cell candidates, were also detected (Tables S1 and S2). Because secreted CRPs are involved in pollen tube guidance in angiosperms, these candidates raise the possibility of diffusible signaling during sperm guidance. Although the cellular origins of these proteins were inferred from gene expression rather than directly established, the high proportion of predicted secreted proteins supports prominent secretory activity in neck cells. Together, the identified candidates include molecular components potentially associated with both diffusible signaling and contact-associated interactions, providing possible mechanisms underlying sperm retention near the archegonium.

### Molecular modules in neck cells shared with angiosperm synergid cells

The secretory signature of cycad neck cells, including proteins associated with extracellular regions, raised the question of whether neck cells and angiosperm synergids share broader molecular features despite their association with different male targets. To examine this possibility, we compared egg versus neck/synergid expression in *C. revoluta*, *A. thaliana*, and *Zea mays* using our cycad data and published angiosperm datasets (*29–31*). After within-species comparison of neck/synergid versus egg expression (fig. S6 and Data S14 and S15), single-copy orthologs showed little overall correlation in expression differences across species (fig. S7 and Data S16). To test whether strongly cell-type-enriched genes nevertheless shared evolutionary relationships, we selected the upper and lower 10% of relative expression differences within each species and classified orthogroups as egg-high or neck/synergid-high if at least one gene met the corresponding threshold (Fig. 4A). We identified 51 neck/synergid-high orthogroups shared exclusively by *A. thaliana* and *C. revoluta*, 56 by *Z. mays* and *C. revoluta*, and 22 across all three species. The threshold was applied to individual genes, but an orthogroup was counted when any constituent gene satisfied the criterion; therefore, the overlapping orthogroups need not contain the same one-to-one orthologs across all species. In 19 of the latter, high-expression genes in the two angiosperms were orthologous. Only 12 egg-high orthogroups were shared across all three species. This contrast motivated a direct test of whether the neck/synergid overlap was greater than expected given differences in orthogroup membership and copy number. Permutation tests (2,000 iterations), stratified by expressed gene copy number, showed greater-than-expected overlap among neck/synergid-high orthogroups in all pairwise comparisons (P < 0.001; Fig. 4B and Data S16). The three-species overlap involving orthologous high-expression genes in both angiosperms was 2.54-fold above expectation (19 observed versus 7.5 expected; P < 0.001). Egg-high overlap exceeded expectation only between the angiosperms. This signal was strongest at the top 5% and 10% expression-difference thresholds (fig. S8). Thus, the shared neck/synergid-associated orthogroups were not explained solely by random overlap under the tested copy-number-controlled null model.

**Fig. 4.**
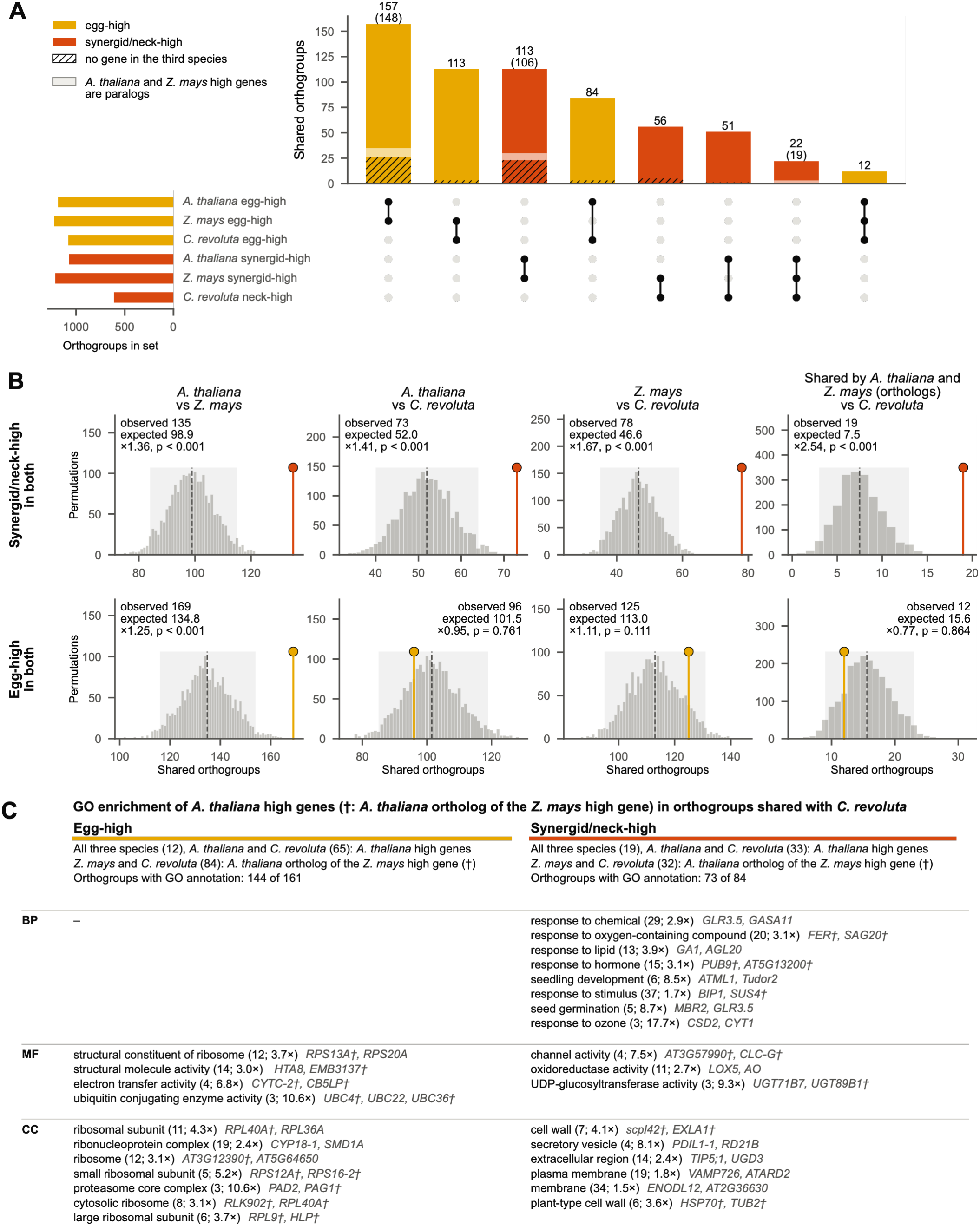
Shared molecular features between neck cells of *Cycas revoluta* and angiosperm synergid cells. (**A**) UpSet plots showing overlaps of egg-high and synergid/neck-high orthogroups among *Arabidopsis thaliana*, *Zea mays*, and *C. revoluta*. Hatched portions indicate orthogroups lacking genes in the remaining species. Light-colored portions indicate paralogous high-expressing genes between angiosperms; parenthetical numbers indicate orthogroups containing orthologous high-expressing genes. (**B**) Observed orthogroup overlaps (colored points and lines) compared with null distributions from 2,000 permutations (histograms). Pairwise comparisons include three-species overlaps and paralogous high-expressing genes. Dashed lines indicate the permutation means, and shaded regions indicate the 95% permutation intervals. (**C**) Gene ontology (GO) terms enriched among egg-high (left) and synergid/neck-high (right) orthogroups shared between *C. revoluta* and one or both angiosperms. GO annotations were based on *A. thaliana* genes (one-sided Fisher’s exact tests, Benjamini–Hochberg correction, FDR < 0.1). Parenthetical values indicate orthogroup counts and fold enrichment. Up to two representative *A. thaliana* genes are shown for each term. † indicates the *A. thaliana* gene most closely related to a high-expressing *Z. mays* gene in the OrthoFinder gene tree.

For Gene Ontology (GO) enrichment analysis, we considered orthogroups shared between *C. revoluta* and either angiosperm species, in addition to those shared across all three species (Data S17). GO annotations were assigned using *A. thaliana* high-expression genes or, where applicable, the closest *A. thaliana* orthologs of *Z. mays* high-expression genes. The analysis associated shared egg-high orthogroups primarily with ribosomal, proteasomal, and other intracellular functions, whereas shared neck/synergid-high orthogroups were enriched for responses to chemicals, hormones, lipids, and other external stimuli, as well as secretory vesicles, extracellular regions, plasma membranes, and cell walls (Fig. 4C). Representative *A. thaliana* genes in these orthogroups included VAMP726, ENODL12, FER, and GLR3.5, associated with vesicle trafficking, extracellular interfaces, and receptor-mediated signaling (*12*, *21*, *32*, *33*). FERONIA- and ENODL-family members participate in pollen tube reception in angiosperms. Proteins corresponding to *C. revoluta* members (A_DN5732_c0_g2_i1.p1 and A_DN2333_c0_g1_i1.p1) of the FERONIA-related and ENODL-associated orthogroups were also detected in fertilization fluid (Fig. 4C and Table S1 and Data S13 and S17). In our previous phylogenetic analysis, the *C. revoluta* malectin-domain-containing receptor-like kinase (A_DN168901_c0_g1_i1.p1) in a clade containing Arabidopsis FERONIA and ANXUR proteins was also detected in fertilization fluid (*3*). Although shared orthogroup membership does not establish one-to-one orthology or functional conservation, these findings raise the possibility that related molecular modules participate in contact-associated interactions with male targets in both neck cells and synergid cells. On the male side, sperm-expressed candidates included receptor-like kinases, glycosidases, lipases, oxidases, peptidases, and AGPs, which may also contribute to interactions with female cells (Table S3). Together with the behavioral observations, these findings suggest that molecular modules partly shared with angiosperm synergids may contribute to sperm retention near cycad neck cells, potentially through contact-associated interactions (Fig. 5).

**Fig. 5.**
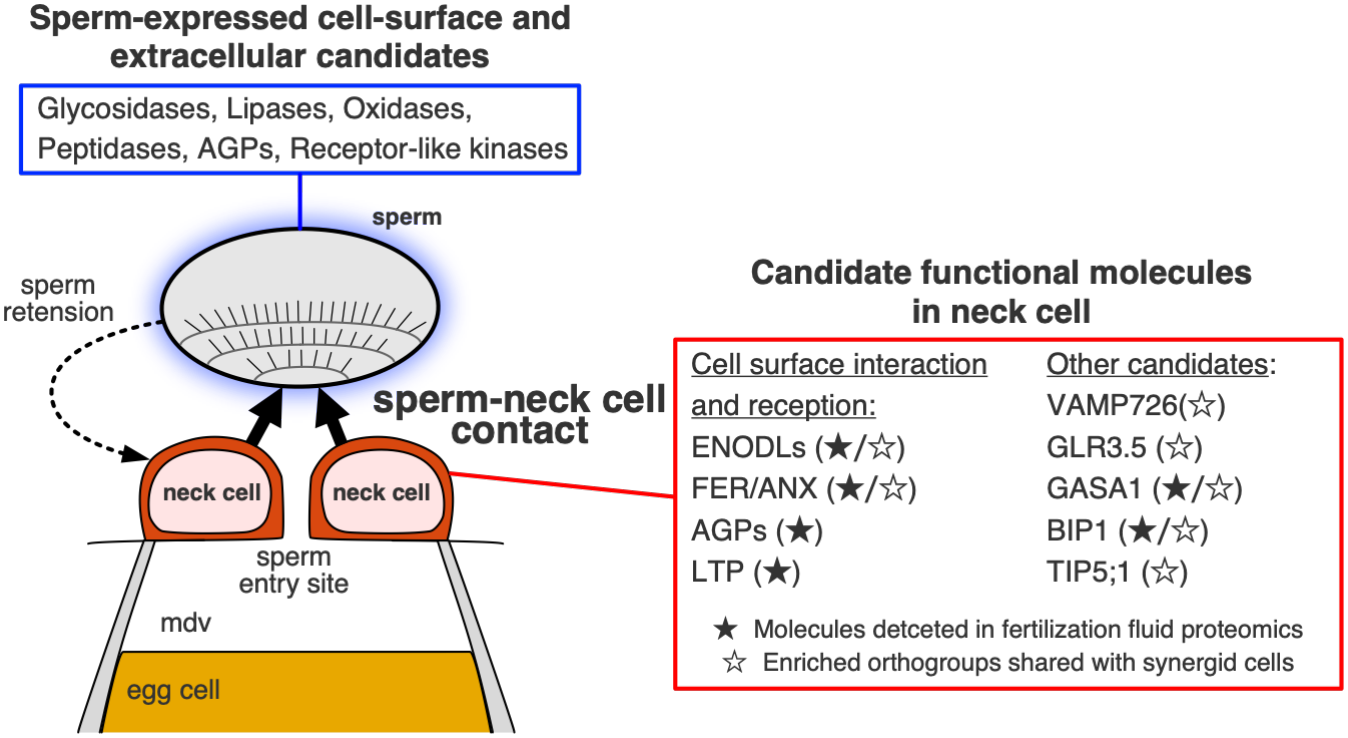
Proposed model of sperm–neck cell interactions during fertilization in *Cycas revoluta*. Candidate molecules potentially involved in sperm–neck cell interactions are shown for neck cells (red box) and the sperm cell surface (blue box). Interactions between these molecules may contribute to sperm retention near the archegonium. Sperm guided by the neck cells subsequently enter the egg-containing region, including an egg cell and the medium formed by degeneration of ventral canal cell nucleus (mdv).

## Discussion

Our semi-*in vivo* assays showed that intact archegonia retained motile sperm nearby for prolonged periods, whereas disruption of neck cells markedly reduced this retention. Retention was maintained after removal of the egg-containing region when neck cells remained intact, supporting a major role for neck cells in sperm retention near the archegonium. Sperm continued swimming even when neck cells and/or the egg-containing region were disrupted or removed, indicating that reduced retention reflected altered interactions with archegonial cells rather than loss of motility. Although observed in only one instance, sperm entry into the egg-containing region after neck-cell disruption suggests that retention and entry may represent distinct aspects of the final approach to the egg, with neck cells contributing primarily to the retention phase.

The prominent secretory signature of neck cells is consistent with previous ultrastructural observations in *G. biloba* and *C. revoluta*, which suggested secretory activity around fertilization (*26*, *28*). Notably, previous electron microscopy revealed remnants of sperm flagella near the center of the neck-cell cluster in *C. revoluta* (*26*), providing morphological evidence consistent with physical contact between sperm and neck cells. Our identification of extracellular and cell-surface-associated protein candidates in fertilization fluid provides complementary molecular evidence for potential contact-associated interactions. Together, these observations raise the possibility that interactions involving physical contact contribute to sperm retention near the archegonium, alongside potential diffusible signaling mediated by secreted factors.

A particularly intriguing finding is the molecular resemblance between cycad neck cells and angiosperm synergids, despite their interactions with fundamentally different male targets. The shared orthogroups include gene families associated with extracellular signaling and cell-surface processes, among which FERONIA-related and ENODL-associated proteins are notable because members of these families participate in pollen tube reception in *A. thaliana* (*12*, *21*). This correspondence raises the possibility that related molecular components contribute to interactions between female reproductive cells and motile sperm or pollen tubes, potentially including physical contact. However, membership in the same orthogroup does not establish that individual genes retain equivalent functions across these lineages. Moreover, the developmental origins of neck cells and synergids differ: cycad archegonia arise from initials within a multicellular female gametophyte, whereas angiosperm synergids differentiate within the embryo sac (*22*, *23*, *34*). Thus, the observed functional and molecular parallels do not necessarily imply developmental homology or conservation of an identical guidance mechanism.

These parallels are particularly relevant to understanding the evolutionary diversification of fertilization mechanisms in land plants. In bryophytes and ferns, motile sperm reach archegonia through water-mediated movement, and archegonial tissues have been implicated in sperm attraction (*1*, *35*). Among seed plants, cycads and *G. biloba* retain motile sperm, whereas conifers and gnetales rely on pollen tubes to deliver nonmotile male gametes (*2*, *5*, *6*, *36*). Despite these differences, archegonial development follows closely similar patterns in cycads, *G. biloba*, and many conifers, beginning with archegonial initials within multicellular female gametophytes (*22*, *23*, *34*). This structural and developmental correspondence highlights the profound relevance between the evolutionary history of female reproductive structures and changes in the mechanisms of male gamete delivery. Meanwhile, angiosperm synergid cells perform guidance and reception functions in an anatomically different reproductive system. Despite their distinct developmental origins and fundamentally different male targets, cycad neck cells and angiosperm synergids occupy corresponding positions adjacent to the egg and exhibit unexpected functional and molecular similarities. These parallels provide a functional and molecular basis for understanding across the entire land plant lineage how female reproductive cell functions relate to the evolution of sperm- and pollen tube-mediated fertilization.

## Acknowledgments

For the sampling of cycad ovules, the authors thank Dr. Tokushiro Takaso (Iriomote Island on Okinawa) for his extensive support during the field surveys on Iriomote Island. We also thank University of Miyazaki, the Koshikawa Botanical Gardens (The University of Tokyo) and Ms. Tamiko Nakano of Hotel Painu Maya (Iriomote Island, Okinawa) for providing the cycad plant materials. Cycad materials were also grown along prefectural road no. 367 in Tsunehisa, Miyazaki city, Japan. We thank Ayami Furuta for technical assistance for RNA sequencing. ChatGPT (OpenAI, GPT-6.2) was used for translation and language refinement of the manuscript and figure legends.

## Author contributions

Conceptualization: Y.T., S.O., T.H.; Data curation: Y.T., K.K., E.M., S.S.; Methodology: Y.T., S.O., T.H.; Resources, Y.I.; Investigation: Y.T., K.K., E.M., S.S., T.S., S.M.; Supervision: T.H.; Visualization: Y.T.; Writing – original draft: Y.T.; Writing – review & editing: S.O., K.K., E.M., S.S., T.S., Y.I., S.M., T.H.

## Data, code, and materials availability

All source movies and scripts are available on Zenodo (the access is temporarily restricted) (*37*). Raw RNA sequencing reads are available at NCBI Sequence Read Archive (accession no. PRJNA1567563; the access is temporarily restricted). The proteomics data generated in this study have been deposited in the jPOST repository under project ID JPST004850 and ProteomeXchange accession number PXD082748. Other raw data are shown in supplementary data in this paper.

## Supplementary Materials

Materials and Methods

Figs. S1 to S8

Tables S1 to S3

References (*1–37*)

Movies S1 to S7

Data S1 to S18

