## Supplemental figures and tables for "Egg-accessory cells show evolutionary parallels in sperm and pollen tube guidance"

Corresponding author: toyama.yukiho.r@gmail.com


**The PDF file includes:**

Materials and Methods
Figs. S1 to S8
Tables S1 to S3

**Other Supplementary Materials for this manuscript include the following:**

Movies S1 to S7
Data S1 to S18

### Materials and Methods

#### Plant materials, sperm isolation and microscopic observations

Ovules of C. revoluta Thunb. were collected approximately three months after pollination from plants growing on Iriomote Island, Okinawa, Kibana campus of University of Miyazaki and prefectural road no.367, Miyazaki, and the Koishikawa Botanical Gardens of The University of Tokyo, Tokyo. Female gametophyte tissues were dissected from the ovules, and sperm were isolated using previously established procedures and sperm isolation medium (*3*). Images of female gametophyte tissues were acquired using a stereomicroscope (SMZ745T, Nikon) equipped with a digital camera (EOS Kiss X7i, Canon), whereas sperm were imaged using an inverted microscope (Observer Z1, Zeiss) equipped with a digital camera (Axiocam, Zeiss) (Fig. 1A).

#### *In vitro* and semi-*in vivo* sperm observation systems

For *in vitro* observations, isolated sperm were introduced into a glass-bottom dish (D11140H, Matsunami) containing sperm isolation medium. For semi-*in vivo* observations, sperm were introduced into the archegonial chamber of dissected female gametophyte tissues containing intact archegonia, with the chamber filled with the same medium (Fig. 1B).

Movies were recorded at 30 frames per second (fps) in both systems. *In vitro* observations were performed using a stereomicroscope (SZX7, Olympus) equipped with an iPhone 8 camera (12MP Wide, Apple) attached to an eyepiece adapter (i-NTER LENS [MR-6i], Micronet). Semi-*in vivo* observations were performed using either a digital camera (Everio GZ-HM199-S, JVC) attached to a stereomicroscope (SZX7, Olympus) or a digital camera (EOS Kiss X7i, Canon) attached to a stereomicroscope (SMZ745T, Nikon). Spatial calibration was performed using a stage micrometer at the corresponding magnifications, yielding pixel sizes of 8.54 µm for *in vitro* observations and 2.12 µm for semi-*in vivo* observations. All movies used in this research are provided in Data S1.

Movies were converted into JPEG image sequences using FFmpeg before analysis in Fiji (ImageJ). For *in vitro* observations, square regions of identical pixel dimensions were cropped from the movies. For semi-*in vivo* observations, regions centered on the neck-cell cluster were cropped, with crop dimensions varying among movies. Sperm that approached the neck-cell cluster while moving randomly in the archegonial chamber were selected for analysis. Upon reaching the neck cell cluster, these sperm either remained there without further movement or swam away after a certain period. Because it was impossible to distinguish whether those that remained were being actively attracted to the cluster or had simply lost their motility, only the sperm that eventually swam away were included in this analysis. Sperm positions were tracked at 0.2-s intervals by marking the center of each sperm cell using the Multi-point Tool in Fiji (ImageJ), and the resulting coordinates were obtained using the Measure function (Fig. 1, C and D). Cumulative migration distances were calculated by summing the distances between successive coordinates recorded at 0.2-s intervals (Fig. 1E). For semi-*in vivo* observations, the time point at which sperm first came within 150 µm of the center of the neck-cell cluster was defined as $t = 0$, with preceding time points assigned negative values (Fig. 1F).

#### Disruptions of neck and egg cells

Neck cells were disrupted by gently tearing them with the tip of a glass capillary (G-1) drawn thin using a puller (PC-100) and mounted on a micromanipulator (MN-153) (all from NARISHIGE), after which the exposed surface was washed with sperm isolation medium. For conditions 2 and 4, all neck cells in the neck-cell cluster were disrupted. The capillary was manipulated to avoid penetrating or damaging the underlying egg-containing region. The integrity of the egg-containing region was initially assessed by confirming that its contents were not released following neck-cell disruption. To assess whether neck-cell disruption damaged the underlying egg-containing region, female gametophytes subjected to neck-cell disruption were examined histologically (fig. S2).

The tissues were fixed in PBS containing 4% (v/v) paraformaldehyde, 0.28 M sucrose, and 0.1% glutaraldehyde. Vacuum infiltration was performed for 1 h, and the samples were stored at 4 °C for at least one week. Fixed tissues were dehydrated through a graded ethanol series (60, 70, 80, 90, 95, and 100%; 1 h at each concentration) and transferred sequentially to ethanol: Technovit 7100 Solution I mixtures at ratios of 2:1, 1:1, and 1:2 (2 h each), followed by overnight incubation in the 1:2 mixture at 4 °C. The samples were then immersed in 100% Technovit 7100 Solution I for 24 h at 4 °C, after which the solution was replaced with fresh Technovit 7100 Solution I and infiltration was continued for approximately one week. Finally, the tissues were embedded in Technovit 7100 Solution II, incubated overnight at 4 °C, and dried under reduced pressure to allow resin polymerization. The embedded tissues were sectioned at a thickness of 5 µm using a microtome (HM355 S, MICROM), stained with 0.2% (w/v) toluidine blue, and observed under a light microscope (BX51, Olympus).

Egg-containing regions, including the egg cell and the medium formed by degeneration of the ventral canal cell nucleus, were disrupted by cutting through the regions and surrounding female gametophyte tissue with a scalpel. Any remaining contents were washed away with sperm isolation medium.

Five experimental conditions were established based on the semi-*in vivo* system: condition 1, neither neck cells nor the egg-containing region was disrupted; condition 2, all neck cells were disrupted while the egg-containing region was preserved; condition 3, the egg-containing region was disrupted while neck cells were preserved; condition 4, both neck cells and the egg-containing region were disrupted; and condition 5, both neck cells and the egg-containing region were excised together with surrounding tissues using fine forceps.

#### Sperm trajectory analysis

Sperm trajectories recorded under the five semi-*in vivo* conditions were analyzed using the tracking and cumulative migration distance calculation methods described above. For each cropped movie, the center of the image was defined as the spatial origin, corresponding to the center of the neck-cell cluster or its original position following excision. The crop dimensions, origin coordinates, and sperm trajectory coordinates for each movie are provided in Data S2 to S7.

To characterize temporal changes in sperm proximity to the neck-cell cluster, the distance between each sperm and the origin was calculated at successive time points using Python (v3.8.8) with NumPy and pandas (Data S2 to S7). The resulting distance trajectories from all cropped movies were plotted together for each experimental condition (Fig. 2C). To quantify sperm retention near the neck-cell cluster, the retention duration for each cropped movie was calculated as the time interval between the first and last time points at which the sperm was located within 150 µm of the origin. When multiple cropped movies of the same sperm were obtained from the same original movie, the average of their duration values was calculated to derive a single value for that sperm. For recordings yielding only one cropped movie for the same sperm, the individual retention duration was used without averaging. These sperm retention duration values were used to generate box plots and perform statistical comparisons among the five conditions (Data S8). Box plots were generated using Matplotlib. All pairwise comparisons among the five conditions were performed using Welch’s *t*-tests, and the resulting p-values were adjusted using the Benjamini–Hochberg procedure to control the false discovery rate (Data S9). Adjusted *P* values below 0.05 were considered statistically significant.

##### Fertilization-fluid collection and proteomic sample preparation

Fertilization fluid was collected from ovules of *C. revoluta* between 10 and 20 October 2024, immediately before fertilization. The fluid contained pollen tube contents released upon rupture, including sperm, and fluid originating from the female gametophyte, including the archegonia. Ovules were gently opened after sperm release from pollen tubes but before sperm passage through the neck cells, and the fluid was collected using a pipette. Approximately 10 µL of fluid pooled from multiple ovules was prepared per biological replicate ($n = 3$). Samples were immediately frozen at −80 °C and shipped under frozen conditions for proteomic analysis.

Cryopreserved fertilization-fluid samples were processed using a methanol–chloroform precipitation protocol. Methanol and chloroform were added to each sample and mixed thoroughly. Following centrifugation at 15,000 × g for 5 min, a protein layer appeared at the interface between the upper aqueous and lower organic phases. The upper phase was removed, methanol was added, and samples were centrifuged again at 15,000 × g for 3 min to recover the proteins as a pellet. Pellets were resuspended and denatured in 8 M urea in 50 mM Tris-HCl (pH 8.0), reduced with TCEP, and alkylated with iodoacetamide. Proteins were digested sequentially with Lys-C and sequencing-grade trypsin at enzyme-to-protein ratios (w/w) of 1:100 and 1:50, respectively. Lys-C digestion was performed for 3 h at 37 °C, followed by overnight digestion with trypsin at 37 °C. The resulting peptides were analyzed by LC-MS/MS using a Q Exactive mass spectrometer (Thermo Fisher Scientific).

##### Proteomic data processing and transcriptome analyses

To incorporate short coding sequences into the proteomics reference, de novo transcriptome assembly was performed using Trinity v2.11.0 with the RNA-seq datasets generated in this study (Data S10). TransDecoder v5.5.0 was used to predict coding sequences (CDSs), retaining complete open reading frames containing both start and stop codons. For each transcript, the longest predicted CDS was selected. Short CDSs of 210–299 bp were extracted, and sequences fully contained within any of the previously established 77,449 CDSs (≥300 bp) were removed to exclude redundant fragments. The remaining short CDSs were combined with the previously established 77,449 CDSs. For both sets, where multiple isoforms were assigned to the same gene, only the longest CDS was retained. The final proteomics reference comprised 39,314 CDSs, including 17,741 CDSs (≥300 bp) derived from the previous reference and 21,573 newly assembled CDSs of 210–299 bp (Data S11 and S12). CDS identifiers beginning with “A” and “B” corresponded to the longer and shorter CDS sets, respectively.

The 39,314 CDSs were translated into protein sequences and used as the reference database for protein identification. Protein identification and quantification were performed using DIA-NN (version 1.8.1). An initial predicted spectral library was used, followed by spectral library generation from the DIA data and reanalysis. The search allowed tryptic cleavage at K/R, with up to two variable modifications (methionine oxidation and protein N-terminal acetylation), and mass tolerances of 10 ppm for both MS1 and MS2. Precursor-level and protein-group-level FDR thresholds were set at 1%. For downstream analyses, the protein groups reported by DIA-NN were mapped to their corresponding CDS identifiers. When a protein group was assigned to multiple CDSs, each associated CDS was considered detected and assigned the same quantitative value. CDSs with numerical quantitative values reported by DIA-NN in all three biological replicates were retained, yielding 2,788 CDSs representing the detected fertilization-fluid proteome (Data S13).

A kallisto v0.46.2 index was constructed using these 2,788 CDSs, and paired-end RNA-seq reads from the samples listed in Supplementary Dataset X were re-quantified using default parameters. Estimated transcript counts (est_counts) were used for subsequent expression analyses.

For PCA, lowly expressed CDSs were filtered using edgeR's filterByExpr, followed by TMM normalization and logCPM transformation using calcNormFactors and limma's voom, respectively. PCA was performed using prcomp with scaling of each CDS. Developmental-stage differences were assessed separately for neck- and egg-cell transcriptomes by PERMANOVA using Euclidean distances calculated from logCPM values, with 9,999 permutations implemented in vegan's adonis2.

##### Estimation of the proteins derived from neck cells or egg-containing regions

To identify candidate proteins associated with specific cell types contributing to the fertilization fluid, differential expression analysis was performed on the estimated counts of the 2,788 CDSs using the limma-voom framework in R. Samples were classified into four groups: egg-containing regions (ecr; $n = 9$), neck cells (nc; $n = 9$), female gametophyte tissues excluding archegonia (fg; $n = 3$), and male gametophytic samples comprising pollen tubes and sperm (male; $n = 2$). These four groups can serve as sources of substances found in the fertilization fluid. In contrast, substances derived from leaves cannot enter the fertilization fluid, so they were excluded from this analysis. Lowly expressed CDSs were removed with edgeR's filterByExpr, counts were TMM-normalized, and linear modeling with empirical Bayes moderation was performed using limma-voom.

Six contrasts were defined: ecr versus the other three groups, nc versus the other three groups, fg versus the other three groups, combined ecr and nc versus combined fg and male, combined ecr, nc and fg versus male, and male versus the other three groups. Where multiple groups were pooled within a contrast, their mean expression values were weighted according to the numbers of samples in each group. CDSs with a log2 fold change greater than 2 and a Benjamini–Hochberg-adjusted $P$ value (FDR) below 0.01 in each contrast were designated as upregulated DEGs of that contrast (fig. S5 and Data S13). Upregulated DEGs were then assigned to six mutually exclusive categories (ecr, nc, fg, ecr-nc, ecr-nc-fg and male). DEGs upregulated in both male and any female contrast were removed from all categories. DEGs upregulated in both ecr and nc were assigned to ecr-nc, and those upregulated in fg and in either ecr or nc to ecr-nc-fg. Otherwise, DEGs upregulated in a single cell type (ecr, nc or fg) were retained in that category, even if they were also upregulated in a pooled contrast, and DEGs upregulated only in a pooled contrast were assigned to ecr-nc or ecr-nc-fg (Fig. 3B and Data S13).

Putative secreted and extracellularly associated proteins were identified using SignalP v6.0 and TMHMM v2.0 as proteins with a predicted signal peptide and at most one predicted transmembrane helix (PredHel $\leq 1$), which may correspond to the signal peptide or a terminal membrane anchor. The proportion of putative secreted and extracellularly associated proteins was calculated relative to the number of DEGs in each category (Fig. 3C and Data S13). Functional descriptions and Pfam annotations were obtained from eggNOG-mapper outputs (Tables S1 and S2).

#### Cross-species transcriptome comparison and ortholog analysis

Egg-cell and synergid-cell transcriptome data for *A. thaliana* and *Z. mays* were obtained from published datasets (*39–41*). For *A. thaliana*, TPM values were obtained from Supplementary Table S5 of Susaki et al. (2021). For *Z. mays*, RNA-seq reads were quantified using kallisto v0.52.0 against the B73 NAM-5.0 reference transcriptome. Egg- and neck-cell RNA-seq data from *C. revoluta* generated in this study were quantified using kallisto v0.52.0 against a reference comprising 17,741 CDSs, obtained by retaining the longest isoform per gene from the previously established 77,449 CDSs. In this analysis, the mean values from 9 samples each for the neck cells and egg-containing regions in cycad were also used.

To correct for differences in transcript abundance distributions, TPM values were normalized within each species using median-of-ratios size factors calculated from genes detected in all samples. Log2 fold changes (log2FC) were calculated as log2[(mean normalized TPM in egg cells + 1)/(mean normalized TPM in synergid or neck cells + 1)] (fig. S6 and Data S14). Genes with a mean normalized TPM $\geq 1$ in either cell type were considered expressed. Egg-high and synergid/neck-high genes were defined as the top and bottom 10% of log2FC values of expressed genes within each species, respectively, with an additional absolute log2FC threshold of 1.

Orthogroups and pairwise orthologs were identified using OrthoFinder v3.1.5 with default parameters and one protein sequence per gene. Cross-species expression patterns were compared at the orthogroup level. Log2FC values of one-to-one orthologs were compared between species using Spearman's rank correlation (fig. S7 and Data S16).

#### Shared orthogroups and permutation analysis

Orthogroups containing at least one egg-high or synergid/neck-high genes were compared across the three species, and their overlaps were visualized using UpSet plots (Fig. 4A and Data S15). Orthology between high-expressing genes was assessed using OrthoFinder gene trees, and orthogroups containing paralogous high-expressing genes in the two angiosperms were distinguished in Fig. 4A.

To evaluate whether orthogroup sharing exceeded random expectations, observed overlaps were compared with null distributions generated by 2,000 permutations. Because our question concerned excess sharing, one-sided tests were used throughout. Orthogroup membership was shuffled within strata defined by the expressed copy number of each orthogroup in each species (the number of its expressed genes; the combination across species, with values $\geq 4$ for pairwise and $\geq 3$ for three-species comparisons pooled). Pairwise comparisons were restricted to orthogroups expressed in both species and included orthogroups with paralogous high-expressing genes. For the three-species comparison, which was restricted to orthogroups with orthologous high-expressing genes in both angiosperms, the assignment of high-expression status in *C. revoluta* was randomized among orthogroups expressed in all three species. Observed overlaps were compared with permutation-derived expected values and 95% intervals (Fig. 4B and fig. S8). Sensitivity analyses were performed using alternative log2FC thresholds and orthogroup-level expression estimates obtained by summing normalized TPM within each orthogroup (Data S16).

#### Gene ontology enrichment analysis

Gene ontology (GO) enrichment analysis was performed at the orthogroup level using *A. thaliana* GO annotations from the GO Consortium. For orthogroups containing high-expressing A. thaliana genes, GO terms were assigned from all such genes. For orthogroups shared only between C. revoluta and Z. mays, GO terms were assigned from the *A. thaliana* gene most closely related to the high-expressing *Z. mays* gene in the OrthoFinder gene tree, regardless of its expression pattern. Orthogroups containing paralogous high-expressing genes in the two angiosperms were excluded.

GO enrichment analysis was performed for egg-high and synergid/neck-high orthogroups shared between *C. revoluta* and one or both angiosperms, as well as those shared exclusively between the two angiosperms. Background sets comprised orthogroups expressed in all three species or both angiosperms, respectively, with GO annotations derived from all expressed *A. thaliana* genes in each orthogroup; orthogroups without GO annotations were excluded. Enrichment was assessed using one-sided Fisher's exact tests for terms assigned to at least three orthogroups in the set, with Benjamini–Hochberg correction within each GO namespace. Terms with FDR $< 0.1$ were considered enriched (Fig. 4C and Data S17).

#### Identification of plasma membrane and extracellular matrix localized proteins of sperm

To identify candidate genes that may function in interactions between sperm and female archegonial cells, sperm specifically expressed genes predicted using Signal-P v6.0 and TMHMM v2.0 were identified as potential factors localized to the plasma membrane and extracellular matrix of the cycad sperm. The sperm specifically expressed genes and eggNOG-mapper v2.1.9 annotation used for this analysis were obtained from datasets of our previous study (3). Within the sperm specifically expressed genes, 51 CDSs, which were predicted to possess a signal sequence based on Signal-P v6.0, had 0 or 1 predicted transmembrane helices based on TMHMM v2.0, and were detected in Data S12, were selected. In addition, of the 51 CDSs, 31 CDSs that were annotated by eggNOG-mapper were presented in Table S3 (Data S18).

#### AI-assisted code development

Claude (Anthropic, Claude Opus 5.5) was used for the writing, modification, and debugging of scripts for data analysis, data plotting, and dataset preparation, as well as for the writing of dataset descriptions. The analytical procedures were designed by the authors. No AI-assisted tools were used to generate or edit schematic diagrams or other illustrative figures.

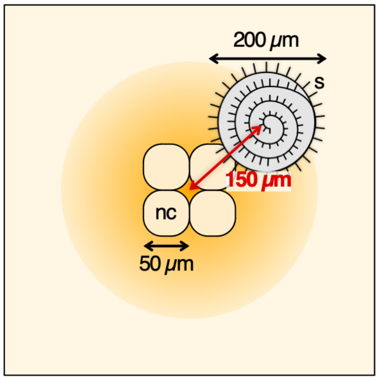


**Fig. S1. Schematic of sperm swimming around neck cells.**
The diameter of sperm (s) is approximately 200 µm, and that of neck cells (nc) is about 50 µm; when the distance between the centers of s and nc is less than 150 µm, they are considered to be in contact.

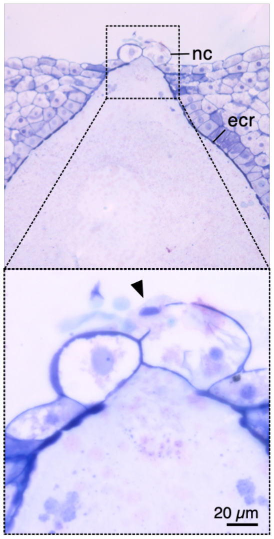


**Fig. S2. Neck cells disrupted with a glass capillary.**
A hole indicated with an arrowhead was made by the tip of glass capillary on the successfully disrupted neck cell (nc). Only the contents of the neck cell are released and egg-containing region (ecr) is intact.

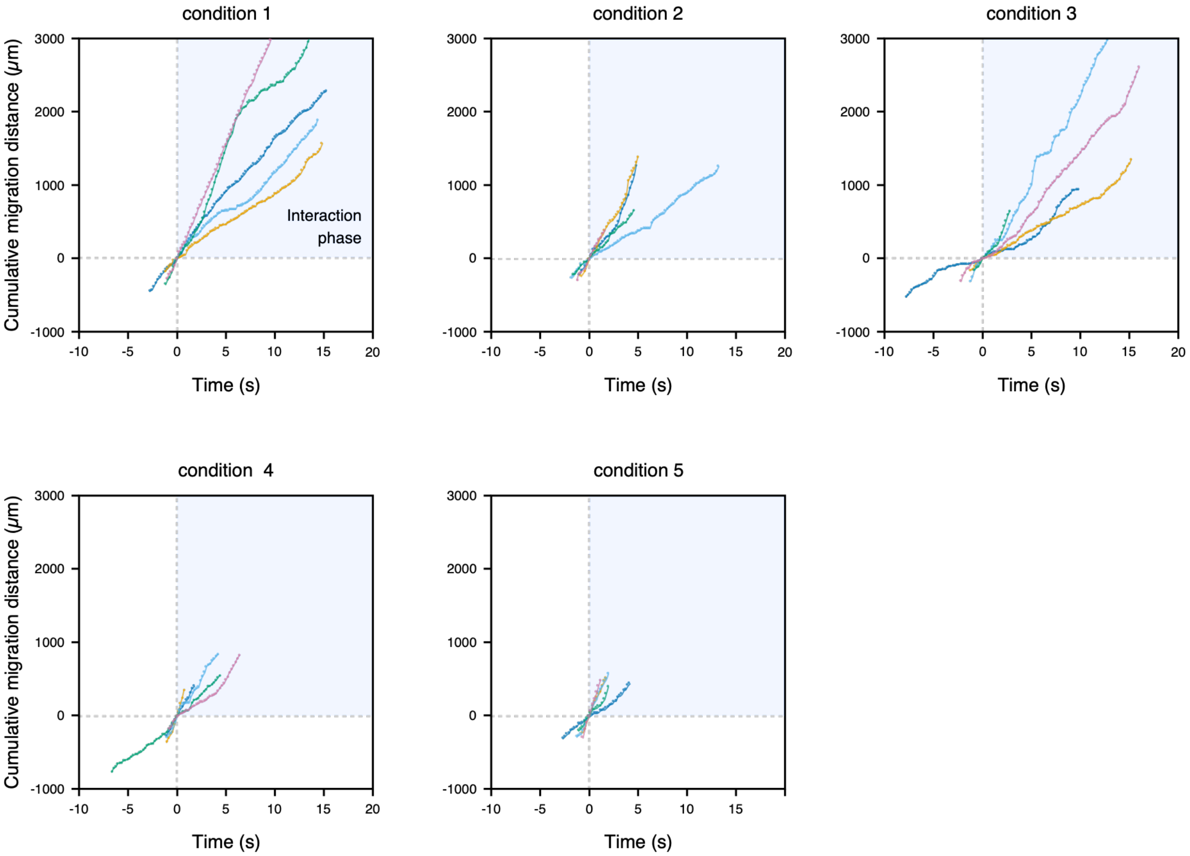


**Fig. S3. Cumulative migration distances of the representative five sperm in the five conditions.**

Dots represent the migration distance measured at 0.2-second intervals. The point at which sperm first came within 150 µm of the center of neck-cell cluster was defined as $t = 0$.

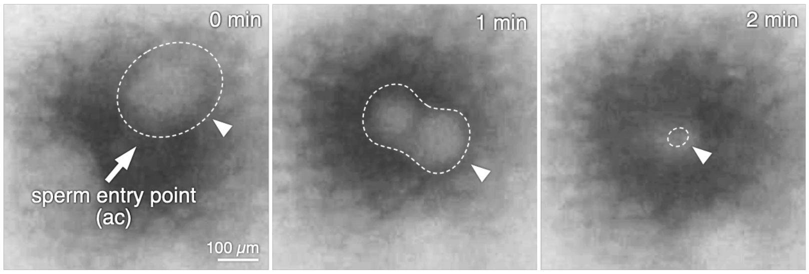


**Fig. S4. Time lapse images of sperm entering the egg-containing region under condition 2, in which only neck cells were disrupted.**
Arrowheads and dotted outlines indicate the sperm. The sperm cell was entered through the small hole formed at the archegonial center.

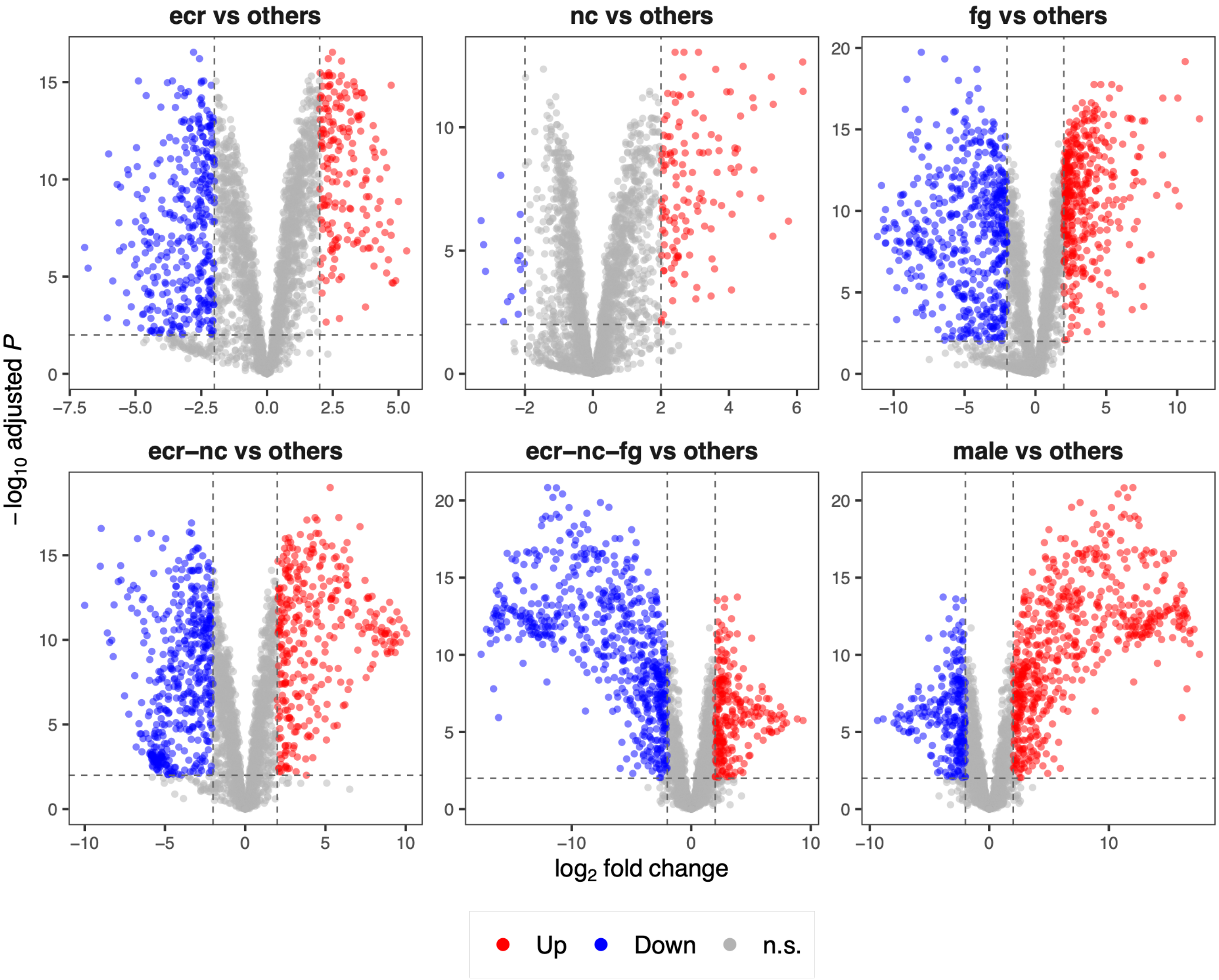


**Fig. S5. Volcano plots of DEGs in each cell type.**
Genes with logFC > 2 and adjusted p-value < 0.01 are plotted. Genes with up-regulated in expression are shown in red , down-regulated are in blue, and no change are in grey. ecr, egg-contaning region; nc, neck cell; fg, female gametophyte; ecr-nc, egg-containing region and neck cell; ecr-nc-fg, egg-containing region, neck cell, and female gametophyte; male, pollen tube and sperm.

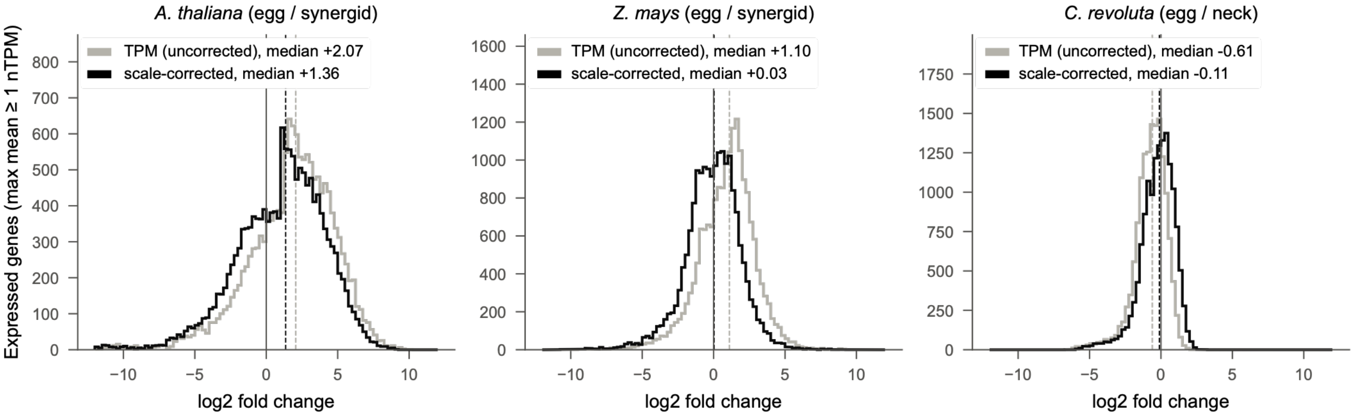


**Fig. S6. Distributions of log2 fold changes before and after scale correction.**

Histograms of log2(egg/synergid) in *Arabidopsis thaliana* and *Zea mays*, and log2(egg/neck) in *Cycas revoluta*, for expressed genes. Values from uncorrected TPM are shown in grey and scale-corrected values in black. Dashed lines indicate the medians, which are given in the key.

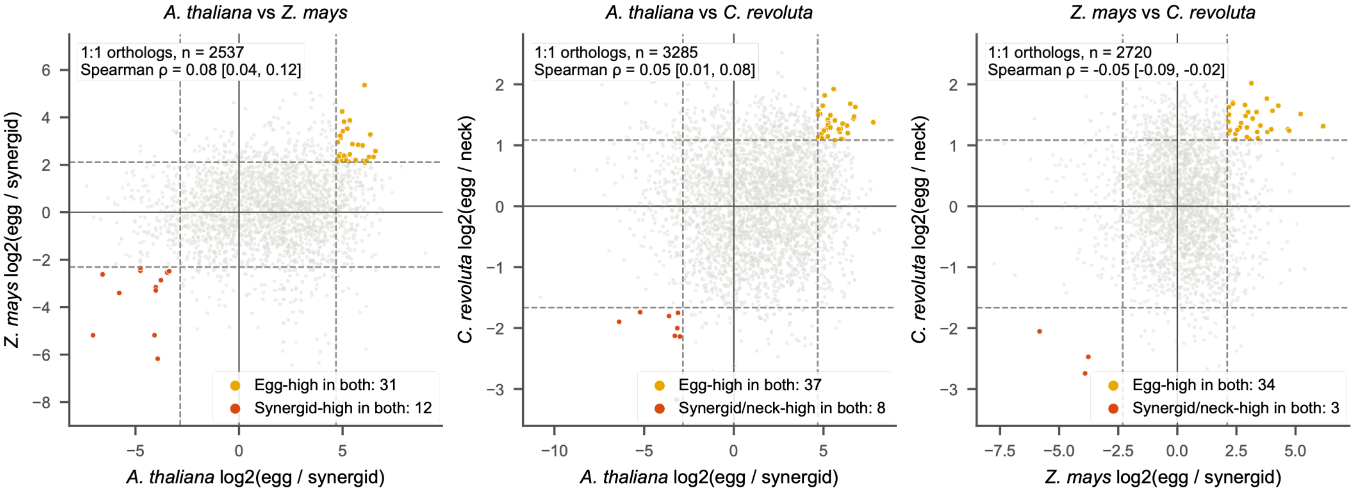


**Fig. S7. Log2 fold changes of one-to-one orthologs.**

Each point is a pair of one-to-one orthologs, plotted by its log2 fold change in the two species. Pairs that are egg-high in both species are shown in yellow and pairs that are synergid/neck-high in both in red. All other pairs are shown in grey. Dashed lines indicate the thresholds for egg-high and synergid/neck-high genes in each species. The number of pairs and Spearman's $\rho$ with its 95% confidence interval are given in each panel.

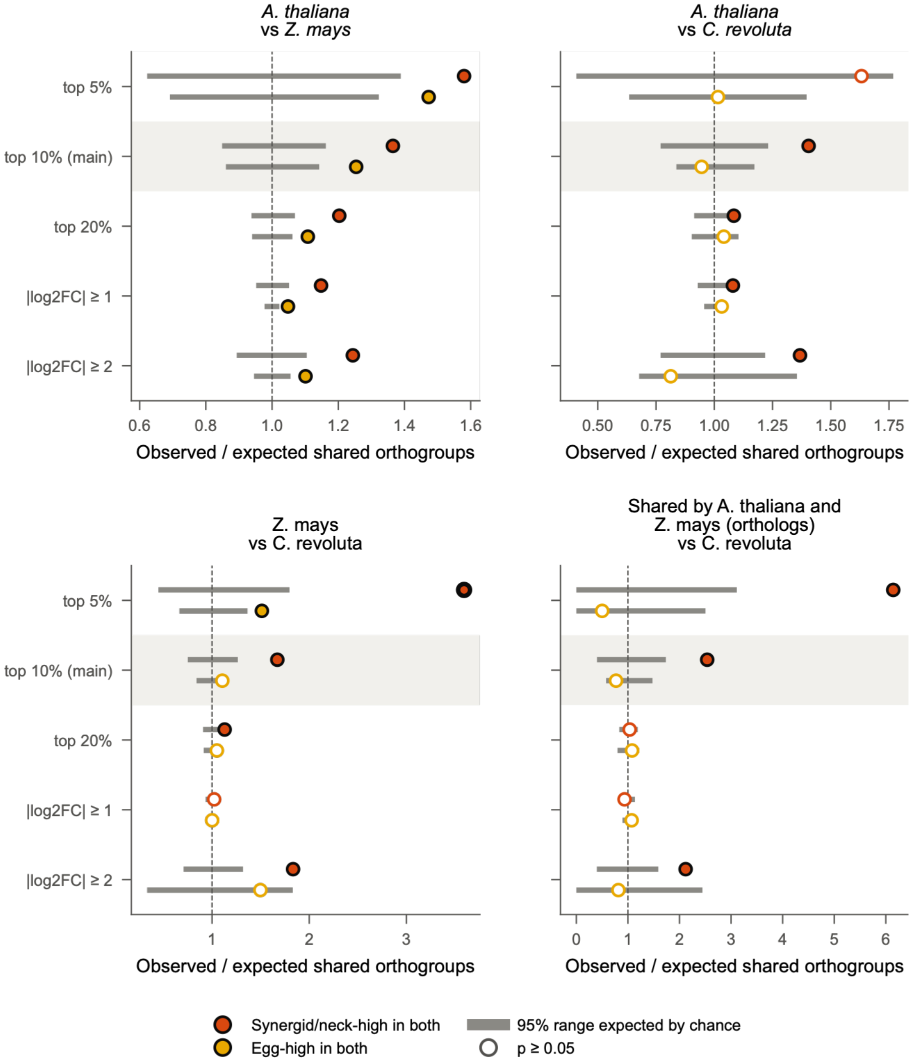


**Fig. S8. Sensitivity of shared orthogroup enrichment by high-expression thresholds.**

Observed-to-expected ratios of shared egg-high (yellow) and synergid/neck-high (red) orthogroups under different high-expression thresholds. The four panels show comparisons between *Arabidopsis thaliana* and *Zea mays* (upper left), *A. thaliana* and *Cycas revoluta* (upper right), *Z. mays* and *C. revoluta* (lower left), and orthogroups containing orthologous high-expressing genes in both angiosperms compared with *C. revoluta* (lower right). High-expression genes were selected using the top or bottom 5%, 10% (main analysis), or 20% of egg-versus-synergid/neck log2 fold changes, or absolute log2 fold-change thresholds of 1 or 2. Points indicate observed-to-expected ratios based on 2,000 permutations, and horizontal lines indicate the corresponding 95% permutation intervals. Filled circles indicate significant enrichment ($P < 0.05$), whereas open circles indicate nonsignificant enrichment ($P \geq 0.05$). The vertical dashed line indicates the null expectation (observed/expected = 1), and the shaded row indicates the threshold used in the main analysis.

| **CDS ID** | **Description** | **PFAMs** | **Length** (aa) | **$Log_2$abundance** |
| --- | --- | --- | --- | --- |
| **A_DN4800_c0_g2_i1.p1** | Glycosyl hydrolase family 71 | Glyco_hydro_71 | 457 | 24.3 |
| **A_DN2551_c0_g1_i1.p1** | beta-D-xylosidase 7 | Fn3-like, Glyco_hydro_3, Glyco_hydro_3_C | 812 | 23.0 |
| **A_DN24817_c0_g1_i2.p1** | non-specific phospholipase | Phosphoesterase | 537 | 20.8 |
| **A_DN2333_c0_g1_i1.p1** | Early nodulin-like protein | Cu_bind_like | 297 | 20.3 |
| **A_DN161357_c0_g1_i2.p1** | Subtilisin-like protease | Inhibitor_I9, PA, Peptidase_S8 | 779 | 20.3 |
| **A_DN32893_c0_g1_i3.p1** | alpha-galactosidase | Melibiase_2 | 667 | 20.2 |
| **A_DN37368_c0_g1_i2.p1** | Protein of unknown function (DUF3455) | DUF3455 | 356 | 19.9 |
| **A_DN13225_c0_g1_i1.p1** | Serine threonine-protein kinase | B_lectin, PAN_2, Pkinase, Pkinase_Tyr | 870 | 19.5 |
| **A_DN7704_c0_g1_i2.p1** | Plant lipid transfer protein / seed storage protein / trypsin-alpha amylase inhibitor domain family | LTP_2, Tryp_alpha_amyl | 118 | 19.5 |
| **A_DN27527_c0_g1_i1.p1** | GDSL-like Lipase/Acylhydrolase | Lipase_GDSL | 405 | 18.7 |
| **A_DN186640_c0_g1_i1.p1** | EXORDIUM-like 2 | Phi_1 | 332 | 18.7 |
| **A_DN1185_c0_g1_i1.p1** | Belongs to the peptidase C1 family | Granulin, Inhibitor_I29, Peptidase_C1 | 458 | 18.2 |
| **A_DN184585_c0_g1_i1.p1** | fasciclin-like arabinogalactan protein | Fasciclin | 403 | 18.2 |
| **A_DN9127_c0_g1_i17.p1** | Subtilisin-like protease | Inhibitor_I9, PA, Peptidase_S8 | 811 | 18.1 |
| **A_DN68354_c0_g2_i1.p1** | Belongs to the peptidase S10 family | Peptidase_S10 | 508 | 17.3 |
| **A_DN1848_c0_g3_i1.p1** | Belongs to the heat shock protein 70 family | HSP70 | 665 | 17.0 |
| **A_DN32137_c0_g1_i1.p1** | Belongs to the peptidase A1 family | TAXi_C,TAXi_N | 500 | 16.0 |
| **A_DN17499_c2_g1_i1.p1** | Alpha-L-arabinofuranosidase | Alpha-L-AF_C | 673 | 15.8 |
| **A_DN6504_c0_g1_i4.p1** | Belongs to the 'GDSL' lipolytic enzyme family | Lipase_GDSL | 370 | 15.7 |
| **A_DN81993_c0_g1_i7.p1** | amine oxidase | Cu_amine_oxid, Cu_amine_oxidN2, Cu_amine_oxidN3 | 687 | 15.7 |
| **A_DN4345_c0_g1_i3.p1** | lysM domain-containing | LysM | 417 | 15.4 |
| **A_DN18543_c0_g2_i1.p1** | Kinase-like protein TMKL1 | LRRNT_2, LRR_1, LRR_8, Pkinase, Pkinase_Tyr | 709 | 14.5 |
| **A_DN60993_c0_g1_i1.p1** | Protodermal factor | - | 312 | 13.8 |

**Table S1.** Putative secreted proteins of neck cells.

| **CDS ID** | **Description** | **PFAMs** | **Length** (aa) | **Log$_2$abundance** |
| --- | --- | --- | --- | --- |
| **A_DN25_c0_g2_i2.p1** | Embryo-specific protein 3, (ATS3) | ATS3 | 184 | 24.2 |
| **A_DN2669_c0_g1_i6.p1** | Purple acid phosphatase | Metallophos | 353 | 20.7 |
| **A_DN90906_c0_g1_i1.p2** | Embryo-specific protein 3, (ATS3) | ATS3,PLAT | 171 | 19.0 |
| **A_DN1983_c0_g1_i1.p1** | Protein of unknown function (DUF642) | DUF642 | 371 | 18.4 |
| **A_DN412_c0_g1_i2.p1** | Calreticulin | Calreticulin | 402 | 18.2 |
| **A_DN9392_c0_g1_i1.p1** | Dirigent proteins impart stereoselectivity on the phenoxy radical-coupling reaction, yielding optically active lignans from two molecules of coniferyl alcohol in the biosynthesis of lignans, flavonolignans, and alkaloids and thus plays a central role in plant secondary metabolism | Dirigent | 178 | 18.1 |
| **A_DN185494_c0_g1_i1.p1** | Removal of H(2)O(2), oxidation of toxic reductants, biosynthesis and degradation of lignin, suberization, auxin catabolism, response to environmental stresses such as wounding, pathogen attack and oxidative stress | peroxidase | 342 | 18.1 |
| **A_DN6199_c0_g2_i2.p1** | Removal of H(2)O(2), oxidation of toxic reductants, biosynthesis and degradation of lignin, suberization, auxin catabolism, response to environmental stresses such as wounding, pathogen attack and oxidative stress | peroxidase | 326 | 17.5 |
| **A_DN18531_c0_g1_i2.p1** | germin-like protein | Cupin_1 | 205 | 16.8 |
| **A_DN937_c0_g1_i2.p1** | Belongs to the glycosyl hydrolase 17 family | Glyco_hydro_17, X8 | 489 | 16.6 |
| **A_DN9743_c0_g1_i2.p1** | stigma-specific Stig1 family protein | Stig1 | 143 | 16.2 |
| **A_DN3703_c0_g1_i1.p1** | Peptidyl-prolyl cis-trans isomerase | FKBP_C | 150 | 16.1 |
| **A_DN7959_c0_g1_i1.p1** | Belongs to the glycosyl hydrolase 5 (cellulase A) family | Cellulase, Fascin | 543 | 16.0 |
| **A_DN629_c0_g1_i17.p1** | Acetylajmalan esterase ECO 0000303 PubMed 16133216 -like | Lipase_GDSL | 403 | 15.2 |
| **A_DN24602_c0_g2_i2.p2** | Stigma-specific protein, Stig1 | Stig1 | 143 | 15.0 |
| **A_DN44180_c0_g1_i1.p1** | Plastocyanin-like domain protein | Cu_bind_like | 144 | 14.9 |
| **A_DN575_c0_g1_i64.p1** | Belongs to the peptidase S10 family | Peptidase_S10 | 478 | 14.8 |
| **A_DN1670_c0_g1_i2.p1** | Belongs to the peptidase C1 family | Granulin,Inhibitor_I29, Peptidase_C1 | 461 | 14.8 |

| | | | | |
| --- | --- | --- | --- | --- |
| **A_DN339_c0_g2_i1.p1** | Cupin | Cupin_1 | 248 | 13.4 |
| **B_DN7969_c0_g1_i2.p1** | - | - | 95 | 10.8 |

**Table S2.** Putative secreted proteins of egg cells.

| CDS ID | Description | PFAMs | Signal-P Prediction | TMHMM Prediction |
| --- | --- | --- | --- | --- |
| **A_DN11811_c0_g1_i2.p1** | fasciclin-like arabinogalactan protein | Fasciclin | SP | 1 |
| **A_DN168769_c0_g1_i1.p1** | Fasciclin-like arabinogalactan protein | Fasciclin | SP | 1 |
| **A_DN193162_c0_g1_i1.p1** | fasciclin-like arabinogalactan protein | Fasciclin | SP | 0 |
| **A_DN12556_c0_g1_i2.p1** | phospholipase | - | SP | 0 |
| **A_DN29496_c0_g1_i2.p1** | Belongs to the 'GDSL' lipolytic enzyme family | Lipase_GDSL | SP | 1 |
| **A_DN3684_c0_g1_i4.p1** | Belongs to the 'GDSL' lipolytic enzyme family | - | SP | 1 |
| **A_DN23126_c0_g2_i1.p1** | Belongs to the multicopper oxidase family | Cu-oxidase, Cu-oxidase_2, Cu-oxidase_3 | SP | 0 |
| **A_DN2360_c0_g1_i2.p1** | Belongs to the peroxidase family. Classical plant (class III) peroxidase subfamily | peroxidase | SP | 0 |
| **A_DN17376_c2_g2_i2.p1** | Protein ASPARTIC PROTEASE IN GUARD CELL | TAXi_C, TAXi_N | SP | 0 |
| **A_DN22838_c0_g1_i1.p1** | Belongs to the peptidase A1 family | TAXi_C, TAXi_N | SP | 1 |
| **A_DN2599_c0_g1_i3.p1** | Belongs to the peptidase S10 family | Peptidase_S10 | SP | 0 |
| **A_DN5809_c0_g1_i4.p1** | Belongs to the peptidase A1 family | TAXi_C, TAXi_N | SP | 1 |
| **A_DN6703_c0_g1_i1.p1** | Belongs to the peptidase A1 family | TAXi_C, TAXi_N | SP | 1 |
| **A_DN193842_c0_g1_i1.p1** | chitinase | Glyco_hydro_19 | SP | 1 |
| **A_DN30488_c0_g1_i25.p1** | Belongs to the glycosyl hydrolase 17 family | Glyco_hydro_17, X8 | SP | 1 |
| **A_DN4219_c0_g1_i3.p1** | Belongs to the glycosyl hydrolase 31 family | Gal_mutarotas_2, Glyco_hydro_31, NtCtMGAM_N | SP | 0 |
| **A_DN6693_c1_g1_i1.p1** | Belongs to the glycosyl hydrolase 18 family | Glyco_hydro_18 | SP | 1 |
| **A_DN7452_c0_g1_i1.p1** | Belongs to the glycosyl hydrolase 1 family | Glyco_hydro_1 | SP | 1 |
| **A_DN781_c0_g1_i10.p1** | Belongs to the glycosyl hydrolase 17 family | Glyco_hydro_17, X8 | SP | 1 |
| **A_DN19556_c0_g1_i38.p1** | fertilization | HAP2-GCS1 | SP | 1 |
| **A_DN25875_c0_g1_i4.p1** | fertilization | HAP2-GCS1 | SP | 0 |

| | | | | |
|---|---|---|---|---|
| **A_DN5347_c0_g1_i1.p1** | G-type lectin S-receptor-like serine threonine-protein kinase SD2-5 | B_lectin, Pkinase | SP | 1 |
| **A_DN9520_c0_g1_i1.p1** | LRR receptor-like serine threonine-protein kinase | LRRNT_2, LRR_1, LRR_6, LRR_8 | SP | 0 |
| **A_DN1340_c0_g2_i1.p1** | - | - | SP | 1 |
| **A_DN148272_c0_g1_i1.p1** | Belongs to the oxygen-dependent FAD-linked oxidoreductase family | BBE, FAD_binding_4 | SP | 0 |
| **A_DN1539_c0_g1_i3.p1** | Pollen proteins Ole e I like | Pollen_Ole_e_I | SP | 1 |
| **A_DN1767_c1_g1_i5.p1** | Germin-like protein subfamily 1 member | Cupin_1 | SP | 0 |
| **A_DN2684_c0_g1_i1.p1** | Embryo-specific protein 3, (ATS3) | ATS3 | SP | 1 |
| **A_DN5263_c0_g1_i2.p1** | methylesterase 11 | Abhydrolase_1, Abhydrolase_6 | SP | 0 |
| **A_DN5577_c0_g1_i1.p1** | L-gulonolactone | ALO, FAD_binding_4 | SP | 0 |
| **A_DN6198_c0_g1_i1.p1** | Belongs to the cytochrome b5 family | Cyt-b5 | SP | 0 |

**Table S3.** CDSs predicted to be localized in the sperm plasma membrane and extracellular matrix.

### Other Supplementary Materials

**Movie S1. (separate file)**
A representative cropped movie of freely swimming sperm *in vitro* condition.

**Movie S2. (separate file)**
A representative cropped movie of swimming sperm around neck-cell cluster in semi-*in vivo* condition and condition 1 of Figure 2.

**Movie S3. (separate file)**
A representative cropped movie of swimming sperm around neck-cell cluster in condition 2 of Figure 2.

**Movie S4. (separate file)**
A representative cropped movie of swimming sperm around neck-cell cluster in condition 3 of Figure 2.

**Movie S5. (separate file)**
A representative cropped movie of swimming sperm around neck-cell cluster in condition 4 of Figure 2.

**Movie S6. (separate file)**
A representative cropped movie of swimming sperm around neck-cell cluster in condition 5 of Figure 2.

**Movie S7. (separate file)**
A cropped movie of a sperm entering the egg-containing region shown in Figure S3.

**Data S1. (separate file)**
Correspondence between the original videos and the respective analyses for all cropped movies.

**Data S2. (separate file)**
Sperm tracking data in the *in vitro* assay (c1–c5; 8.54 µm/px, 0.2 s/frame) with the center point of the neck-cell cluster.

**Data S3. (separate file)**
Sperm tracking data for condition 1 (2.12 µm/px, 0.2 s/frame) with the center point of the neck-cell cluster for each movie.

**Data S4. (separate file)**
Sperm tracking data for condition 2 (2.12 µm/px, 0.2 s/frame) with the center point of the neck-cell cluster for each movie.

**Data S5. (separate file)**
Sperm tracking data for condition 3 (2.12 µm/px, 0.2 s/frame) with the center point of the neck-cell cluster for each movie.

**Data S6. (separate file)**
Sperm tracking data for condition 4 (2.12 µm/px, 0.2 s/frame) with the center point of the neck-cell cluster for each movie.

**Data S7. (separate file)**
Sperm tracking data for condition 5 (2.12 µm/px, 0.2 s/frame) with the center point of the neck-cell cluster for each movie.

**Data S8. (separate file)**
Stay duration of sperm within 150 µm of the center of the neck-cell cluster, per track and averaged per sperm.

**Data S9. (separate file)**
P-values of Welch's t-tests on stay duration between all pairs of conditions (raw and Benjamini–Hochberg adjusted).

**Data S10. (separate file)**
Descriptions of SRA samples used for the anlyses in Figure 3.

**Data S11. (separate file)**
Base sequence fasta file of 2,788 CDSs.

**Data S12. (separate file)**
Amino acid sequence fasta file of 2,788 CDSs.

**Data S13. (separate file)**
Attributes of the 2,788 CDSs detected in fertilization fluid via proteomics.

**Data S14. (separate file)**
Egg cell vs synergid or neck cell log2 fold changes of all genes in *Arabidopsis thaliana*, *Zea mays* and *Cycas revoluta*.

**Data S15. (separate file)**
Orthogroups high in the egg cell or in the synergid/neck cell in two or three species.

**Data S16. (separate file)**
Statistics of orthogroup sharing between species.

**Data S17. (separate file)**
GO enrichment of orthogroups shared between species, with the orthogroups and genes behind each enriched term.

**Data S18. (separate file)**
Selection of putative cell membrane or extracellular region located CDSs in sperm specifically expressed CDSs.
